# Fine-tuning a nanopore variant caller for the haploid rice blast fungus *Pyricularia oryzae*: label quality decides indel accuracy

**DOI:** 10.64898/2026.12.12.773510

**Authors:** Roman A. Gorbenko, Alexey A. Lagunin

**Affiliations:** Pirogov Russian National Research Medical University, Moscow, Russia; Institute of Biomedical Chemistry, Moscow, Russia

**Keywords:** *Pyricularia oryzae*, nanopore sequencing, Clair3, variant calling, fine-tuning, training-label quality, indels

## Abstract

**Background:** Portable nanopore sequencing could bring genotyping of the rice blast fungus *Pyricularia oryzae* to the field, but variant callers such as Clair3 ship human or bacterial models; none exists for a haploid filamentous fungus.

**Methods:** We fine-tuned Clair3’s bacterial model on public R9.4.1-era nanopore reads from five *P. oryzae* isolates, with truth variants from their assemblies against 70-15. As six of seven assemblies are ONT-only, we built an independent Illumina truth set for five isolates and used it to clean training labels and as the primary benchmark on a held-out isolate.

**Results:** Assembly-derived SNPs were 98.4–99.7% Illumina-confirmed, but only 47.5–50.0% of indels in ONT MinION assemblies were (84–85% for PacBio/PromethION). On a held-out isolate, the cleaned-label model reached SNP F1 0.953, indistinguishable from Clair3’s chemistry-matched R9.4.1 model and its bacterial model, and indel F1 0.813 versus 0.754 for the R9.4.1 model, 0.724 for uncleaned labels and 0.27–0.61 for R10.4.1 models, through precision (0.93 versus 0.79 for the R9.4.1 model). The hardest lesson came from a model that called only 1 of 276 true deletions: an off-by-one in Clair3’s training-region test, combined with depth-masked truth regions, had silently removed every true deletion from training. We also report six Clair3 training defects exposed by non-human data.

**Conclusions:** Existing Clair3 models already call fungal SNPs at our benchmark’s ceiling; fine-tuning pays off for indels, and only once the training labels have been cleaned of assembly errors and checked for what they actually contain. The model weights are archived on Zenodo (doi:10.5281/zenodo.25050397); the ready-to-run capsule CAPS-2026-00016 calls variants with this model in the cloud and reproduces every result of this paper.

## 1. Introduction

The ascomycete *Pyricularia oryzae*, the causal agent of rice blast, is ranked among the most important fungal plant pathogens [1], and a lineage of the same species causes wheat blast, which has spread from South America to Bangladesh and Zambia [2,3]. Disease management relies on resistant cultivars and fungicides, and genotyping of field isolates informs both: avirulence (*AVR*) effector genes are profiled to follow pathogen populations relevant to resistance deployment [4], the cytochrome *b* mutation G143A confers resistance to quinone outside inhibitor (QoI) fungicides and has become frequent in some field populations of rice isolates [5], and *CYP51* encodes the target of sterol demethylation inhibitor (DMI) fungicides [6].

Portable nanopore sequencing has already moved fungal pathogen genotyping out of the central laboratory: the MARPLE workflow sequences amplicons of variable genes from the wheat yellow rust pathogen on a MinION field-side [7]. Current R10.4.1 flow cells with super-accuracy basecalling make nanopore reads accurate enough for single-nucleotide genotyping, provided an appropriate variant caller is used; most public *P. oryzae* nanopore data, however, were produced earlier, on R9.4.1 flow cells.

Deep-learning variant callers dominate long-read benchmarks. Clair3 combines a fast pileup network with a full-alignment network for difficult candidates [8]. Its released models are trained on human genomes; on bacteria, deep-learning callers including Clair3 outperform traditional callers and can exceed Illumina accuracy with sup-basecalled R10.4.1 data [9], and a bacterial fine-tune of the Clair3 R10.4.1 model is distributed by the Clair3 authors. Filamentous fungal genomes differ from both: ∼40–45 Mb, repeat- and transposon-rich, AT-skewed in repeats, haploid, and with a separate high-copy mitochondrial genome. The models released with Clair3 target human genomes, with the bacterial fine-tune as the only non-human exception, and those distributed with DeepVariant are trained on human data and assume a diploid genome. To our knowledge, no Clair3 or DeepVariant model has been published for a filamentous fungus; we searched the Clair3, Rerio and DeepVariant model repositories and the literature in December 2026 (Supplementary Note S8).

Training a caller requires truth variants, and for non-model organisms truth usually comes from a genome assembly of the same isolate. If that assembly was built from the same nanopore technology, its systematic errors, mainly indels in homopolymers, become labels, and both training and benchmarking reward reproducing them.

Here we (i) fine-tune Clair3 for *P. oryzae*; (ii) measure the quality of assembly-derived truth against independent Illumina data and remove assembly errors from the training labels; (iii) benchmark the fine-tuned model against Clair3’s chemistry-matched, bacterial and generic models and Illumina truth on a held-out isolate, with bootstrap confidence intervals; (iv) document six defects in the Clair3 training pipeline and one silent label-loss failure that non-human data exposed; and (v) release the model on Zenodo and the analysis as a ready-to-run capsule that can be launched in the cloud.

## 2. Materials and methods

### 2.1 Isolates and data

We assembled a public-data panel of seven *P. oryzae* isolates with nanopore reads and deposited genome assemblies. Five isolates were used for training, O-219 was held out for evaluation, and T3 provided an external test from the wheat pathotype. Independent Illumina reads were available for five isolates, including O-219 (Table 1).

**Table 1.**
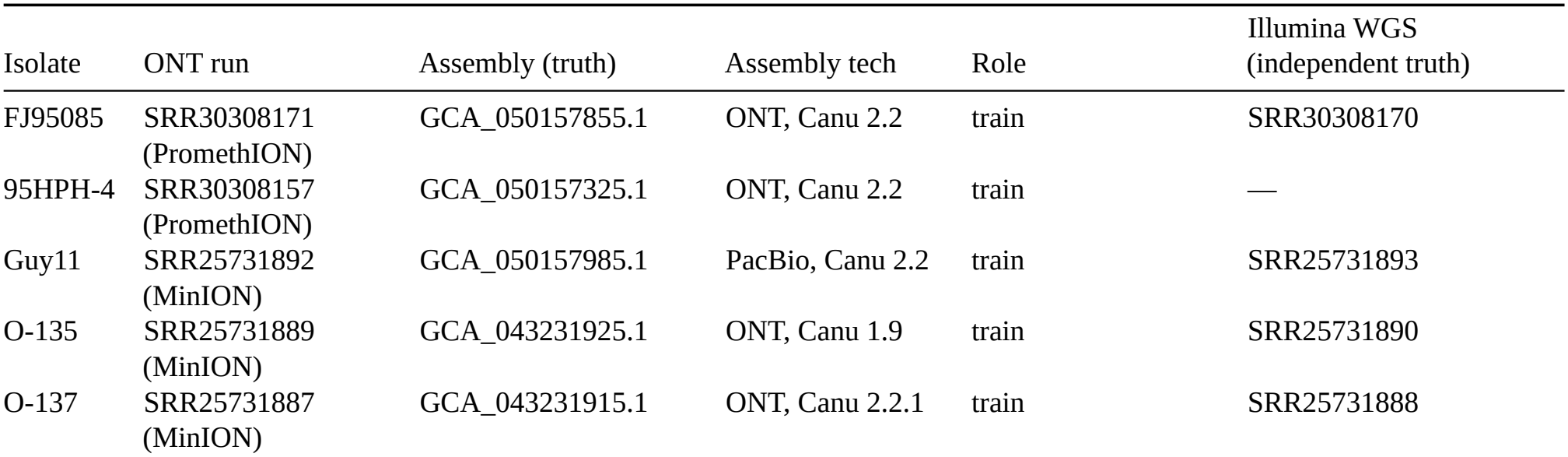
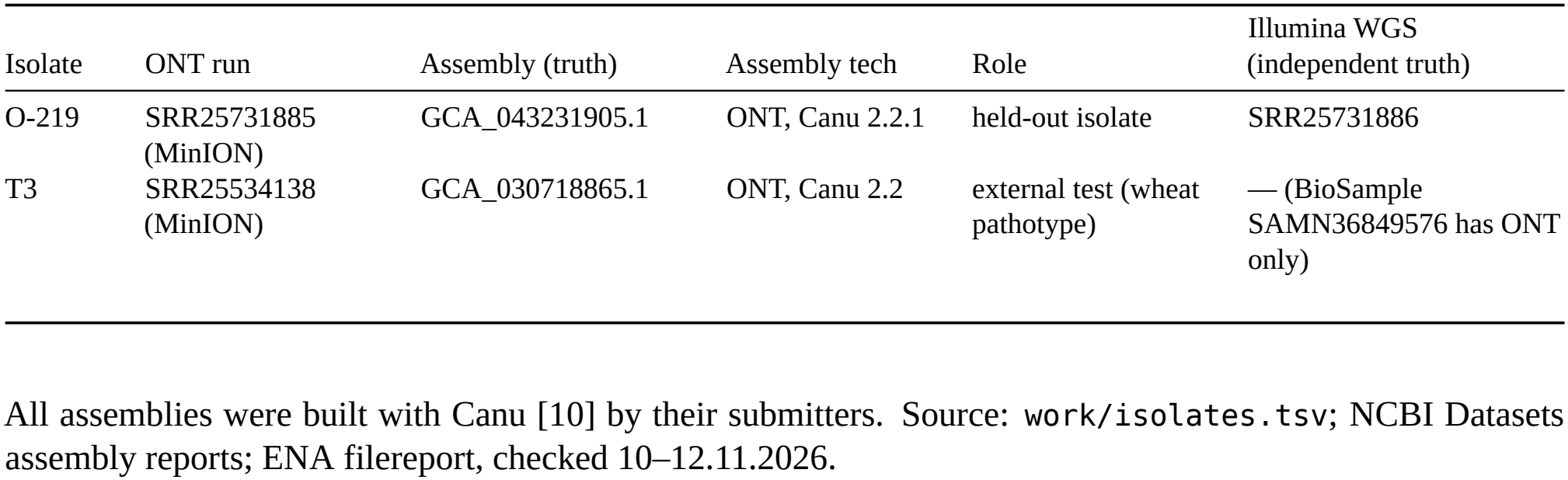
Isolates, accessions and roles.

| Isolate | ONT run | Assembly (truth) | Assembly tech | Role | Illumina WGS (independent truth) |
|---|---|---|---|---|---|
| FJ95085 | SRR30308171 (PromethION) | GCA_050157855.1 | ONT, Canu 2.2 | train | SRR30308170 |
| 95HPH-4 | SRR30308157 (PromethION) | GCA_050157325.1 | ONT, Canu 2.2 | train | — |
| Guy11 | SRR25731892 (MinION) | GCA_050157985.1 | PacBio, Canu 2.2 | train | SRR25731893 |
| O-135 | SRR25731889 (MinION) | GCA_043231925.1 | ONT, Canu 1.9 | train | SRR25731890 |
| O-137 | SRR25731887 (MinION) | GCA_043231915.1 | ONT, Canu 2.2.1 | train | SRR25731888 |
| Isolate | ONT run | Assembly (truth) | Assembly tech | Role | Illumina WGS (independent truth) |
| O-219 | SRR25731885 (MinION) | GCA_043231905.1 | ONT, Canu 2.2.1 | held-out isolate | SRR25731886 |
| T3 | SRR25534138 (MinION) | GCA_030718865.1 | ONT, Canu 2.2 | external test (wheat pathotype) | — (BioSample SAMN36849576 has ONT only) |

All assemblies were built with Canu [10] by their submitters. Source: `work/isolates.tsv`; NCBI Datasets assembly reports; ENA filereport, checked 10–12.11.2026.

#### Sequencing chemistry

All seven nanopore datasets are R9.4.1-era data. The SRA records of Guy11, O-135, O-137 and O-219 state basecalling with Guppy 3.4.4; those of FJ95085 and 95HPH-4 state the Ligation Sequencing Kit 1D; T3 has no description. Read error rates measured against the reference (7–14%, deletions predominating; median read quality Q7–18) are typical of R9.4.1 with Guppy 3–4 and several times those of R10.4.1 with super-accuracy basecalling. We therefore compare the fine-tuned model with Clair3’s R9.4.1 models as the chemistry-matched baseline (Section 2.8).

#### Download integrity

All FASTQ files were verified against ENA `fastq_md5`. Two of seven ONT downloads (95HPH-4, T3) matched the expected size exactly but failed the md5 check: after a dropped connection the ENA server writes a short XML error message into the response body, and a resumed download (`wget -c`) continues after it. We repaired both files by re-fetching only the corrupted byte ranges (`training/ena_repair.py`; Supplementary Note S2).

### 2.2 Reference

*P. oryzae* 70-15 assembly MG8 (GCF_000002495.2; seven chromosomes and 46 unplaced scaffolds) [11] extended with the mitochondrial genome of Guy11 (OP095391.1, 34,865 bp), which MG8 lacks. Chromosome 7 (NC_017854.1) was held out for validation; the other nuclear contigs and the mitochondrial genome were available for training.

### 2.3 Assembly-derived truth and trusted regions

Each assembly was aligned to the reference with nucmer (MUMmer4) [12]; truth variants were taken with `show-snps -C` (alignments with an unambiguous mapping only). Trusted regions, analogous to the high-confidence regions of Genome in a Bottle [13], were built from `dnadiff` many-to-many alignment blocks minus repeats (multi-copy segments from a minimap2 asm20 self-alignment of the reference, ≥500 bp and ≥80% identity, plus dustmasker low-complexity sequence), **minus every reference position covered by more than one raw nucmer alignment**. The last step was added after Illumina data showed that `show-snps -C` silently drops SNPs at ambiguously aligned positions while the many-to-many blocks keep these positions trusted, so that 2.2–2.6 Mb per isolate (6–7% of the trusted region; 0.7 Mb in T3) carried true SNPs labelled as reference (Supplementary Note S3). Final trusted regions spanned 33.9–34.9 Mb per isolate.

### 2.4 Independent Illumina truth

For the five isolates with Illumina WGS (Table 1), reads were trimmed with fastp [14], aligned with bwa-mem2 [15] and duplicate-marked with samtools [16]. Variants were called by two haploid callers, bcftools call `--ploidy 1` [16] and freebayes 1.3.10 `-p 1` [17], and normalised with `bcftools norm`. The Illumina truth is their intersection with allele fraction ≥0.9, QUAL ≥30 and depth ≥10. The Illumina region is the trusted region intersected with callable sequence, defined by depth (MAPQ ≥20, BQ ≥20, deletions counted, `samtools depth` `-J`) within [max(10, 0.25 × median), 2 × median]. We used separate medians for nuclear and mitochondrial sequence because mitochondrial depth was 5–60 times nuclear (median 567–4831× vs 70–118×), then excluded ±10 bp around sites called by only one caller or with allele fraction in (0.2, 0.9). Illumina regions spanned 34.0– 34.5 Mb.

### 2.5 Cleaning the training labels

For training isolates with Illumina data, the training region was set to trusted ∩ Illumina region minus ±10 bp around every disagreement between assembly truth and Illumina truth (exact allele match after normalisation, `bcftools isec`), and training truth to the assembly truth without the disagreeing variants. In this region, every label is supported by two independent technologies. For 95HPH-4 (no Illumina), ±10 bp around every assembly indel was masked and only SNP labels were kept. After cleaning, no mitochondrial variant remained in any training isolate (all 26 and 8 mitochondrial indels of the O-135 and O-137 assemblies were homopolymer indels absent from Illumina data at 500–4800× depth); Clair3 samples non-variant candidates in proportion to true variants, so the mitochondrial genome contributed no tensors.

### 2.6 Read processing and training data

ONT reads were subsampled to ∼100× (seqkit [18], seed 42), aligned with minimap2 `-ax map-ont` [19] and downsampled to 80, 60, 40 and 20% for multi-depth training. Truth was unified with the reads by Clair3 Representation Unification (haploid). Full-alignment and pileup tensors were generated with Clair3 CreateTrainingTensor within the training regions (non-variant ratio 1), and merged into bins; chromosome 7 bins formed the validation set. The final (v4) training set comprised 264,899 full-alignment tensors carrying 1,841 deletion and 1,874 insertion labels; label composition by class was audited before every training round (Section 3.3).

### 2.7 Fine-tuning

Base model: `r1041_e82_400bps_sup_v430_bacteria_finetuned` (Clair3 v1.0.10, TensorFlow 2.8), the Clair3 authors’ fine-tune for haploid bacterial genomes; it was trained for R10.4.1 reads, so fine-tuning on our R9.4.1-era reads adapts it to both the organism and the chemistry. The fine-tuned model keeps the name of its base model (`r1041_e82_400bps_sup_v430_moryzae_finetuned`) for traceability; it is a model for R9.4.1-era reads. Train.py with learning rate 5 × 10^−7^, up to 10 epochs, Clair3 defaults otherwise (focal loss, RAdam with Lookahead), `--add_indel_length True` for the full-alignment network. The checkpoint with minimum validation loss was selected. “Epoch 0” is the validation loss of the unmodified base model on the same validation bins, computed with the loss and data order of Train.py (`training/eval_val_loss.py`). Training ran on 8 CPU cores; profiling showed Train.py to be limited by HDF5 reading, with no meaningful speed-up on a T4 GPU.

#### Clair3 training defects

Training on haploid, sparse fungal truth exposed six defects in Clair3 v1.0.10, all reported upstream (HKU-BAL/Clair3 #466–#470, #489) and patched or worked around in our recipe (Supplementary Note S1). The maintainers fixed #466 and #468–#470 in Clair3 v2.0.4 (PR #473) and closed #467: 1. SplitExtendBed drops the last region (no final flush) (#466); 2. CreateTrainingTensor raises IndexError for candidates <16 bp from contig ends (#467); 3. Tensor2Bin stops at an empty batch after ratio filtering, truncating bins (#468); 4. Train.py: bins with <2000 tensors give a negative dataset size (#469); 5. Train.py: a hard-coded `‘_20_’ not in f` silently excludes the 20%-depth bins of the multi-depth recipe (#470); 6. the training-array builder tests truth variants and candidates against the training BED with a 1-based position on a 0-based interval tree (`clair3/utils.py`, `is_region_in(tree, ctg, pos)`), i.e. it checks the base *after* the variant start (for a deletion, the first deleted base) (#489; present in v2.0.5).

Defect 6 is harmless with BED files that include deleted bases, but combined with a depth-derived region in which every true deletion leaves a one-base hole, it removed all deletions from training (Section 3.3).

### 2.8 Evaluation

We evaluated whether fine-tuning improved variant calling beyond existing Clair3 models and whether any improvement depended on the quality of the training labels. The primary comparison used independent Illumina truth on an isolate excluded from training; assembly-derived truth provided secondary comparisons.

Models: fine-tuned (this work); the chemistry-matched Clair3 models `r941_prom_hac_g360+g422` (“R9.4.1 hac”) and `r941_prom_sup_g5014` (“R9.4.1 sup”), run with Clair3 v2.0.5 in PyTorch format; the R10.4.1 models bacterial v430 and generic `r1041_e82_400bps_sup_v420`; and, for the label-quality analysis, the model fine-tuned on uncleaned labels (v2). Clair3 v2.0.5 with PyTorch weights reproduces v1.0.10 calls (Section 2.9). Calls with `run_clair3.sh` and the flags of the production pipeline (`--platform ont --haploid_sensitive --include_all_ctgs`). Variants were compared with vcfdist 2.6.3 [20], using PASS calls only and haploid genotypes recoded as homozygous to match the truth. We report true-positive (TP), false-negative (FN) and false-positive (FP) variant events, precision, recall and F1. True negatives (TN) are not defined by this event-based comparison: the evaluation regions do not specify a common set of negative variant events, particularly for indels. TN is therefore marked not applicable in Supplementary Table S9; reference-base counts cannot be substituted for negative-event counts.

- **Primary:** O-219 against the Illumina truth within its Illumina region.
- **Secondary:** O-219 and T3 against assembly truth within trusted regions; the mitochondrial genome and amplicon loci (cyt *b, CYP51, Bos1, AVR-Pita*) intersected with trusted regions. T3 is reported with the caveat that its truth assembly was built from the same ONT reads that are being called.

Because left-normalised homopolymer indels are anchored on the base before the run, a deletion in a masked homopolymer has its deleted bases in the mask (vcfdist drops it as a border variant) while an insertion at the same place is scored; we therefore subtracted the low-complexity mask extended by 1 bp to the left from every evaluation region, so that both are excluded. Homopolymer and other low-complexity sequence were evaluated separately against a second O-219 Illumina truth built in the trusted region without the low-complexity mask (“Illumina incl. low complexity”; +0.57 Mb). Quality thresholds were chosen per model and variant type at maximal F1 (vcfdist “BEST”); calls were filtered at these thresholds before evaluation. 95% confidence intervals and paired differences of F1 were obtained by block bootstrap over 100 kb genome blocks (2000 replicates; `training/analysis/bootstrap_ci.py`). Accuracy versus depth was measured on O-219 subsampled to 10, 20, 30 and 50× (samtools, seed 42; mean depth 86.9×).

### 2.9 Reproducibility, capsule and model archive

The whole computation (download → truth → tensors → training → evaluation → packaging) is one notebook, `training/full_run_clair3_moryzae.ipynb` in the onsiteseq_rice repository, run locally with `training/local/run_local.py`; label-cleaning steps are idempotent patches in `training/local/`. Full retraining from public reads takes about a day and a half on 8 CPU cores, most of it downloads, alignment and tensor generation (Supplementary Note S4).

#### Ready-to-run capsule

The calling pipeline with the fine-tuned model is released as the OnSiteSeq capsule CAPS-2026-00016 [21]: a Docker image (linux/amd64, fixed by its digest `sha256:ce1f06ec…bdb7c0`) that contains Clair3 1.0.10, the fine-tuned, bacterial and generic models, the reference, the truth sets and the published calls, and runs without network access. It is launched in OnSiteSeq Cloud (https://cloud.onsiteseq.io) and needs no local installation. In call mode the capsule calls SNPs and indels in the user’s nanopore reads (subsampling to ∼100×, minimap2, Clair3 with the selected model) and reports the target loci (cyt *b, CYP51, Bos1, AVR-Pita*); the O-219 and T3 reads from ENA are recognised by checksum, and their calls are compared with the numbers published here. In `reproduce` mode it recomputes every table of this paper from the released calls and truth sets in minutes, with no input data. Before registration, `call` on the full O-219 reads, run without network access, reproduced the published calls. Results are for research use only. The capsule contains the fine-tuned, bacterial and generic models; the R9.4.1 comparison (Section 3.4) is in the repository (`training/analysis/r941check/`).

#### Model archive

The model itself, for users who run Clair3 on their own, is deposited on Zenodo as version 1.0.0 (doi:10.5281/zenodo.25050397) [22]. The record contains two archives: TensorFlow checkpoints tested with Clair3 v1.0.10 and PyTorch weights validated with Clair3 v2.0.5. Each archive includes the pileup and full-alignment weights, a short README, the BSD 3-Clause licence and SHA256 checksums. No manuscript, reference sequences, reads or evaluation bundle are included in the Zenodo record; the executable analysis is released separately as the capsule described above. The TensorFlow weights are byte-identical to those in the capsule.

The PyTorch weights were produced with the upstream `convert_tf_checkpoint_to_torch.py` under TensorFlow 2.15 (Keras 2) and, independently, with a converter that assigns every variable explicitly; both gave identical weights, and Clair3 v2.0.5 with the PyTorch model reproduced the v1.0.10 calls on O-219 (identical PASS sites and genotypes). Under Keras 3 (TensorFlow ≥ 2.16), the upstream converter restores no weights and reports no error; we reported this upstream (#488).

## 3. Results

### 3.1 Assembly-derived truth is reliable for SNPs but not for indels

Within the Illumina regions, 98.4–99.7% of assembly SNPs were confirmed by Illumina truth, but indel confirmation depended on the assembly technology (Table 2). In the three ONT MinION assemblies only 47.5–50.0% of indels were confirmed; the PacBio assembly of Guy11 reached 85.2% and the PromethION assembly of FJ95085 83.9%. About half of the unconfirmed assembly indels in the MinION assemblies (44–52%) changed the length of a homopolymer of ≥4 bp; the rest were distributed across other sequence contexts. Thus assembly-derived truth from nanopore-only assemblies cannot benchmark indel calling, and as training labels it teaches a model to reproduce assembly errors.

**Table 2.** Assembly truth versus Illumina truth within the Illumina region (exact allele match after normalisation). Source: work/vcfdist/asm_vs_illumina_isec.tsv.

| Isolate | Assembly | Region, Mb | SNP: both / asm-only / Illumina-only | SNP confirmed | INDEL: both / asm-only / Illumina-only | INDEL confirmed | Illumina indels in assembly | Asm-only indels in ho-mopolymers ≥4 bp |
|---|---|---|---|---|---|---|---|---|
| Guy11 | PacBio | 34.54 | 1193 / 20 / 116 | 98.4% | 75 / 13 / 13 | 85.2% | 85.2% | 3 / 13 |
| FJ95085 | ONT PromethION | 34.10 | 9460 / 75 / 265 | 99.2% | 483 / 93 / 495 | 83.9% | 49.4% | 28 / 93 |
| O-135 | ONT MinION | 34.00 | 8017 / 46 / 122 | 99.4% | 278 / 307 / 189 | 47.5% | 59.5% | 155 / 307 |
| O-137 | ONT MinION | 34.07 | 9314 / 26 / 232 | 99.7% | 274 / 295 / 111 | 48.2% | 71.2% | 154 / 295 |
| O-219 | ONT MinION | 34.05 | 7567 / 46 / 262 | 99.4% | 257 / 257 / 217 | 50.0% | 54.2% | 114 / 257 |

### 3.2 Training curves

Both networks reached their lowest validation loss early in training: at epoch 2 for full-alignment and epoch 1 for pileup. Table 3 reports the loss at each epoch relative to the unmodified bacterial model (epoch 0), showing the subsequent increase that guided checkpoint selection.

**Table 3.** Validation loss on chromosome 7 by epoch; epoch 0 = unmodified bacterial model on the same validation bins.

|  |  | Epoch |  |  |  |  |  |  |  |  |  |  |  |
| Model | Labels | 0 | 1 | 2 | 3 | 4 | 5 | 6 | 7 | 8 | 9 | 10 | Best |
|---|---|---|---|---|---|---|---|---|---|---|---|---|---|
| Full-alignment | cleaned (v4) | 0.0563 | 0.0186 | **0.0168** | 0.0178 | 0.0190 | 0.0256 | 0.0247 | 0.0247 | 0.0300 | 0.0342 | 0.0363 | 2 |
| Pileup | cleaned (v4) | 0.0155 | **0.0055** | 0.0063 | 0.0076 | 0.0087 | 0.0114 | 0.0137 | 0.0120 | 0.0117 | 0.0151 | 0.0147 | 1 |

Losses are not comparable between label sets (cleaned validation labels are easier). The v4 training bins held 264,899 full-alignment tensors with 1841 deletion and 1874 insertion labels. With uncleaned labels (v2), full-alignment validation loss fell from 0.298 (epoch 0) to 0.081 at epoch 2 and pileup from 0.102 to 0.067 at epoch 1, with overfitting thereafter; two independent v2 runs agreed within 0.01 per epoch and selected the same epoch.

### 3.3 Silent loss of deletions: why label composition must be audited

A first model trained on Illumina-cleaned labels (v3) improved SNP accuracy but called 1 of 276 true deletions in O-219 while calling insertions normally (116 of 138). Its training bins contained no homozygous-deletion labels (gt21 class *DelDel*: 0, versus 5914 with uncleaned labels), although the unified truth files contained 117–241 deletions per training isolate. The cause was an interaction of two individually innocuous choices: depth computed without counting deletions gives depth 0 at every truly deleted base, so the Illumina-derived training region had a one-base hole at each true deletion; and Clair3’s training-array builder tests the base after the variant start (defect 6), which for a deletion is the first deleted base. Both the label and the tensor for every true deletion were discarded, while sequencing-error deletion candidates elsewhere remained as negative examples. The same holes had also excluded all 276 deletions of the Illumina truth from evaluation as “border” variants, hiding the failure from the benchmark until we noticed that only 138 of 474 Illumina indels were scored. Counting deletions in depth (`samtools depth -J`) removed the holes; the retrained model (v4) had 1841 deletion and 1874 insertion labels and is reported below. We now check label composition by class after every change of training labels, and the training notebook stops if any indel class is absent.

### 3.4 Variant-calling accuracy

We compared six models to distinguish the effects of label cleaning, fine-tuning and sequencing chemistry. Table 4 summarises the primary benchmark on held-out O-219 against independent Illumina truth; Supplementary Table S9 provides all event counts, confidence intervals and secondary benchmarks, including low-complexity sequence and T3.

**Table 4.** Primary benchmark on O-219 against independent Illumina truth. Precision, recall and F1 are reported at the maximal-F1 threshold for each model and variant type; ΔF1 is fine-tuned v4 minus the row model, with 95% block-bootstrap confidence intervals. R9.4.1 hac and sup are chemistry-matched baselines; generic and bacterial models are for R10.4.1. TP, FN and FP counts are in Supplementary Table S9. TN is not applicable to this event-based benchmark (Section 2.8).

| Type | Model | Precision | Recall | F1 [95% CI] | ΔF1 [95% CI] |
|---|---|---|---|---|---|
| SNP | **fine-tuned (v4)** | 0.987 | 0.920 | **0.953** [0.920–0.977] | — |
| SNP | uncleaned labels (v2) | 0.977 | 0.923 | 0.949 [0.916–0.973] | +0.004 [0.002–0.006] |
| SNP | R9.4.1 hac | 0.980 | 0.920 | 0.949 [0.914–0.975] | +0.004 [−0.002–0.013] |
| SNP | R9.4.1 sup | 0.958 | 0.922 | 0.940 [0.905–0.967] | +0.013 [0.004–0.026] |
| SNP | generic v420 (R10.4.1) | 0.980 | 0.885 | 0.930 [0.891–0.961] | +0.023 [0.012–0.038] |
| SNP | bacterial v430 (R10.4.1) | 0.987 | 0.914 | 0.949 [0.915–0.975] | +0.003 [−0.001–0.008] |
| INDEL | **fine-tuned (v4)** | 0.933 | 0.720 | **0.813** [0.773–0.854] | — |
| INDEL | uncleaned labels (v2) | 0.723 | 0.724 | 0.724 [0.679–0.767] | +0.089 [0.056–0.123] |
| INDEL | R9.4.1 hac | 0.791 | 0.720 | 0.754 [0.709–0.793] | +0.059 [0.022–0.098] |
| INDEL | R9.4.1 sup | 0.709 | 0.587 | 0.642 [0.595–0.689] | +0.171 [0.127–0.220] |
| INDEL | generic v420 (R10.4.1) | 0.757 | 0.504 | 0.605 [0.549–0.662] | +0.208 [0.155–0.258] |
| INDEL | bacterial v430 (R10.4.1) | 0.175 | 0.606 | 0.272 [0.237–0.309] | +0.542 [0.498–0.584] |

#### SNPs

All models call SNPs well against Illumina truth (F1 0.930–0.953). The fine-tuned model is not distinguishable from the chemistry-matched R9.4.1 hac model (ΔF1 +0.004) or from the bacterial model (+0.003; both CIs include 0) and is better than R9.4.1 sup (+0.013) and the generic model (+0.023). On T3, with 228k assembly SNPs, all six models are within 0.004 F1.

#### Indels

The fine-tuned model has the highest indel F1 against Illumina truth: +0.059 over the chemistry-matched R9.4.1 hac model, +0.089 over the same recipe on uncleaned labels, and +0.21 and +0.54 over the R10.4.1 generic and bacterial models. The gain is in precision at equal recall: R9.4.1 hac, the uncleaned-label and the fine-tuned model all have recall 0.72, with 49, 70 and 13 false indels in the 34 Mb region. The 726 false indels of the bacterial model (precision 0.18) largely reflect the chemistry mismatch (an R10.4.1 model applied to R9.4.1 reads, whose homopolymer errors it has not learned) rather than a bacterial–fungal difference; the comparison with the chemistry-matched model is the one that measures fine-tuning. Including low-complexity sequence lowers indel recall of every model to 0.24–0.39 (Supplementary Table S9); most Illumina-confirmed indels there are homopolymer length changes that no model resolves well. In this benchmark, the fine-tuned and R9.4.1 hac models are indistinguishable (ΔF1 +0.010, CI includes 0), while the rest of the ranking is preserved. On T3, scored against an ONT-only assembly, the R9.4.1 models (+0.035–0.037) and the uncleaned-label model (+0.018) are ahead, as expected if part of that truth consists of nanopore assembly errors that these models reproduce; against assembly truth on O-219 the same pattern appears (indel F1 0.636 for v2 versus 0.574 for v4; Supplementary Table S6), whereas against Illumina truth on the same isolate the order reverses.

### 3.5 Depth

To assess how the models behave when fewer reads are available, we repeated the O-219 evaluation after subsampling to 10, 20, 30 and 50×, alongside the full dataset (87×). Figure 1 shows SNP and indel F1 against independent Illumina truth across these depths; this analysis compares the fine-tuned models with the R10.4.1 bacterial and generic baselines, not the chemistry-matched R9.4.1 models.

**Figure 1.**
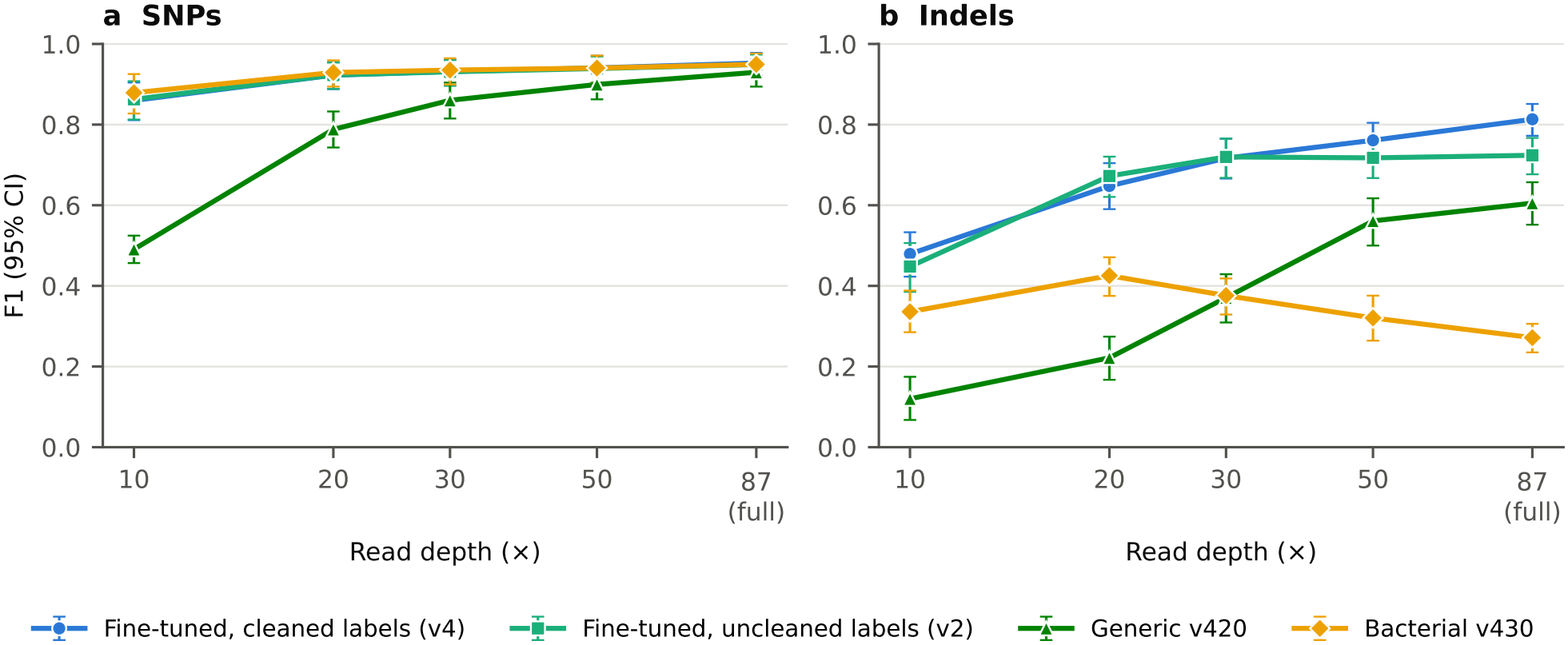
Accuracy versus read depth on O-219 against Illumina truth (subsamples 10, 20, 30, 50× and the full 87×; a – SNPs, b – indels; error bars are 95% block-bootstrap CI). Source figure: `figures/fig1_depth.pdf`.

The R9.4.1 models were not included in this analysis. SNP accuracy of the fine-tuned model remained usable down to low depth (F1 0.860 at 10×, 0.923 at 20×, 0.932 at 30×), whereas the generic model collapsed below 30× (F1 0.491, 0.788 and 0.860 respectively); the bacterial model was marginally better than the fine-tuned one at 10–30× (0.879 versus 0.860 at 10×). Indel accuracy grew with depth for all models, but precision moved in opposite directions: the fine-tuned model gained precision as depth increased (0.51 at 10× → 0.93 at 87×), whereas the bacterial model did not (0.33 at 10×, between 0.28 and 0.38 up to 50×, and 0.18 at 87×), so the indel advantage of fine-tuning is largest exactly at the high coverages used for amplicon sequencing. At 20–30× the two fine-tuned label sets performed alike on indels (F1 0.648–0.717), and the cleaned-label model pulled ahead only at ≥50×.

### 3.6 Mitochondrial genome and resistance loci

The amplicon loci (cyt *b, CYP51, Bos1, AVR-Pita*) intersected with trusted regions contain few variants, so these results are descriptive only. In T3 the fine-tuned and R9.4.1 sup models called all 24 assembly SNPs in the loci without false positives (other models 21–23 of 24). O-219 has 4 SNPs and 2 indels in the loci in its assembly truth; every model called 2 of the SNPs and neither indel. In the mitochondrial genome of O-219, Illumina found no variant, so the 2 SNPs and 12 indels of the assembly truth in the trusted region are most likely assembly errors; the fine-tuned model made 2 indel calls there, the R9.4.1 models 0–3, the generic model 22. No training isolate carried a true mitochondrial variant (Section 2.5), so mitochondrial calling, including cyt *b* G143A, remains unbenchmarked on true variants.

## 4. Discussion

For SNPs, fine-tuning bought nothing measurable over the models that already exist: Clair3’s chemistry-matched R9.4.1 model, and even its R10.4.1 bacterial model, call fungal SNPs as well as ours, so SNP-based resistance genotyping does not require a fungus-specific model. The gain is in indels. Relative to the chemistry-matched model, fine-tuning raised precision from 0.79 to 0.93 at the same recall, cutting false indel calls from 49 to 13, and the margin over R10.4.1 models applied to these reads is far larger. This matters wherever the variant of interest is an indel, such as a frameshift in a coding sequence of a genotyping panel like the effector and fungicide-target loci used here. One caveat follows from our choice of starting point: because the base model was trained for R10.4.1 reads, part of what fine-tuning learned is the chemistry rather than the organism. We did not test fine-tuning from the R9.4.1 model, which might reach the same result with less data.

What produced that gain was the quality of the training labels rather than their number. Cleaning removed about two thirds of the indel labels, from 11,719 to 3,715 full-alignment indel tensors, yet the cleaned model kept the recall of the uncleaned one and made five times fewer false indel calls, 13 against 70. Had we benchmarked against truth derived from the same technology (the assembly truth of T3 or of O-219), the comparison would have reversed and selected the worse model. The same episode argues for a cheap safeguard that is easy to omit: validation loss cannot reveal a missing class, because the v3 validation set lacked deletions in exactly the same way as its training set. Counting labels per class in the final bins costs minutes and caught a failure that the loss curve concealed.

The search for a true mitochondrial variant to benchmark against illustrates how fragile such labels can be in public data. We screened all 152 public *P. oryzae* nanopore runs in ENA at codon 143 of cyt *b*, mapping the first 60 MB of each run to the Guy11 mitochondrial genome; 148 runs covered the codon (Supplementary S7). One isolate carried G143A: ZM1-2, a Zambian wheat-blast strain (BioProject PRJNA849498), in all five of its MinION runs. The capsule [21] called it with both the fine-tuned and the bacterial model (79 of 85 reads, allele fraction 0.93, PASS, with reads from both strands). Illumina reads of the same strain, from a separately submitted DNA sample (SRR19854872), showed the wild-type codon in 219 of 219 reads, as does the deposited assembly (GCA_026261775.1). This is not a basecalling error at a single site: of the 12 mitochondrial SNPs called from the nanopore reads with allele fraction ≥0.8, six, including G143A, were absent from the Illumina reads, whereas for ZM2-1 from the same study all 47 were confirmed, and nuclear SNP concordance was similar for the two strains (82% and 85% at about 8× nanopore and 11× Illumina coverage). The two DNA samples of ZM1-2 therefore carry different mitochondrial haplotypes, as expected from heteroplasmy that resolved differently in two subcultures, or from a mixed culture; public data cannot distinguish these possibilities. For QoI-resistance genotyping this has two consequences. A G143A call should be reported with its allele fraction and treated as a property of the DNA sample rather than of the strain. And public data contain no independently confirmed G143A isolate with nanopore reads, which leaves mitochondrial calling unbenchmarked on true variants.

Several limitations bound these conclusions. Only one held-out isolate has Illumina truth (O-219), and its indel counts are in the hundreds, which is why the bootstrap intervals are wide. Truth for T3 and for the training labels of 95HPH-4 comes from ONT-only assemblies and therefore inherits their systematic errors. No training isolate carries a mitochondrial variant, so mitochondrial calling, including cyt *b*, relies on transfer from nuclear training data and was not benchmarked with true variants, the ZM1-2 signal above being unconfirmed. The model was trained and tested on R9.4.1-era whole-genome data basecalled with Guppy 3–4 at about 100× coverage; its behaviour on current R10.4.1 reads with super-accuracy basecalling, which is the chemistry of the base model, and on PCR amplicons at 10^3^–10^5^× with their chimeras and polymerase errors, is untested. For R10.4.1 data the bacterial model may remain the better choice until a fungal model is trained for that chemistry. Finally, the study rests on five training isolates and a single external pathotype.

## Supporting information

Supplementary Material: Notes S1-S9 with Supplementary Tables

## 5. Data and code availability

- **Reads and assemblies:** public accessions in Table 1.
- **Ready-to-run analysis:** capsule CAPS-2026-00016, https://caps.onsiteseq.io/CAPS-2026-00016 [21]; launched in OnSiteSeq Cloud, https://cloud.onsiteseq.io.
- **Model weights** (TensorFlow and PyTorch, version 1.0.0): Zenodo, https://doi.org/10.5281/zenodo.25050397 [22]. This record contains only the model in two formats, with supporting README, licence and checksums; the evaluation bundle is not part of the Zenodo deposition.
- **Training and evaluation code** (version 1.0.0): Zenodo, https://doi.org/10.5281/zenodo.25664967. This record holds the training notebook and the scripts that drive it, the construction of the truth sets and trusted regions, the independent Illumina truth and label cleaning, the label-composition audit, the evaluation pipeline and its block bootstrap, the driver and metrics table of the depth analysis behind Figure 1, the chemistry-matched R9.4.1 comparison, the G143A screen, the capsule build, and the reports of the Clair3 training defects, each file with a SHA256 checksum. The development repository is https://gitverse.ru/onsiteseq/onsiteseq_rice.
- **Licence:** code and model weights — BSD 3-Clause, with the original notice of The University of Hong Kong for the Clair3 base model and code it derives from; truth sets, regions, calls and result tables — CC BY 4.0.

## Author contributions

R.A.G. designed the study, assembled and curated the data, built the truth sets and the label-cleaning procedure, trained and evaluated the models, diagnosed and reported the Clair3 defects, packaged the capsule and wrote the first draft. A.A.L. supervised the project and revised the manuscript. Both authors read and approved the submitted version.

## Acknowledgements

We thank the authors of the public datasets listed in Table 1 for making their reads and assemblies available, and the Clair3 developers for responding to the defect reports and incorporating the fixes.

## Use of AI-assisted tools

Claude Code (Anthropic) was used throughout this work as a programming and writing assistant: it helped write and debug the training, label-cleaning and evaluation scripts, helped diagnose the Clair3 training defects of Section 3.3. No figure was produced by a generative model: Figure 1 is drawn by `plot_depth.py` (matplotlib) from `depth_metrics.tsv`. Automated assistance is not evidence of correctness, and it does not extend what the data support: every number reported here is produced by the released scripts and recomputed by capsule CAPS-2026-00016. All output was reviewed by the authors, who are responsible for the whole of the submitted work; the tool is not an author.

## Supplementary

All supplementary material is supplied as one document (`supplementary.md`, with PDF and Word versions), which opens with a table of contents; each item below starts on a new page.

- **S1**. Clair3 training defects found on haploid fungal data: reproduction, patches and upstream reports (`training/upstream_issues/`).
- **S2**. ENA download corruption: mechanism, detection, repair (`training/ena_repair.py`).
- **S3**. Label-quality fixes in order of discovery: trusted-region ambiguity (show-snps -C vs many-to-many blocks), mitochondrial depth thresholds, deletion holes (depth without -J) and the asymmetric mask border, with their effect on training and evaluation.
- **S4**. Hardware, wall-clock timings and peak memory (CPU training; GPU profiling).
- **S5**. Per-isolate regions and label counts; genotype composition of the training bins.
- **S6**. Accuracy of all models on O-219 against assembly truth within trusted regions, and on the amplicon loci and mitochondrial genome of O-219 and T3 (source of Section 3.6).
- **S7**. Screening of public nanopore runs for cyt *b* G143A: method, per-run base counts, and the ZM1-2 / ZM2-1 nanopore–Illumina comparison (`training/analysis/g143a_screen/`).
- **S8**. Search for published Clair3 or DeepVariant models for filamentous fungi: repositories examined, queries, date and limitations.
- **S9**. Complete variant-calling benchmark: all event counts, confidence intervals and paired ΔF1 for every model, benchmark and variant type, with a methodological explanation of TN.

