## Supplementary Material: Notes S1-S9 with Supplementary Tables for "Fine-tuning a nanopore variant caller for the haploid rice blast fungus *Pyricularia oryzae*: label quality decides indel accuracy"


#### Contents



**S1. Clair3 training defects found on haploid fungal data** **2**

**S2. Corrupted downloads from ENA** **3**

**S3. Label-quality fixes, in order of discovery** **4**

**S4. Hardware and timings** **5**

**S5. Regions and label composition** **6**

**S6. Accuracy against assembly truth** **7**

**S7. Screening public nanopore runs for cyt *b* G143A** **9**

**S8. Search for published variant-calling models for filamentous fungi** **10**

**S9. Complete variant-calling benchmark** **12**



Paths beginning `training/` refer to the code repository, https://gitverse.ru/onsiteseq/onsiteseq_rice. Paths beginning `work/` and `logs/` refer to the working directory and logs of the run that produced the released model; these are not part of the repository and are quoted here as the provenance of each number.

### S1. Clair3 training defects found on haploid fungal data

Fine-tuning exposed six defects in the Clair3 v1.0.10 training pipeline and one in the TensorFlow-to-PyTorch converter. Each was reproduced, patched locally and reported upstream. Full write-ups with patches: `training/upstream_issues/`.

| # | Defect | Effect on training | Upstream |
| --- | --- | --- | --- |
| 1 | SplitExtendBed does not flush the last region after the merge loop | Empty extend-BED; regions are addressed as `ctg:nan-nan` | #466 |
| 2 | CreateTensorFullAlignment raises `IndexError` for candidates within 16 bp of a contig end; the guard exists only for the Illumina platform | Crash on small contigs, including the mitochondrial genome | #467 |
| 3 | Tensor2Bin stops the tensor stream at the first batch left empty by the non-variant ratio filter | Truncated bins and a broken pipe on sparse truth | #468 |
| 4 | Train.py computes a negative chunk count for bins smaller than the batch size | Negative dataset size, zero training steps, empty logs | #469 |
| 5 | Train.py applies a hard-coded `'_20_' not in f` filename filter, meant to exclude human chromosome 20 | Silently drops every 20%-depth bin of the multi-depth recipe | #470 |
| 6 | The training-array builder (`is_region_in`) tests truth variants and candidates with a 1-based position against a 0-based interval tree, so the base after the variant start is checked | For a deletion the first deleted base is tested; with a depth-derived BED this removed every deletion from training (Note S3) | #489 |
| 7 | The TensorFlow-to-PyTorch converter restores no weights under Keras 3 and reports no error | A converted model that calls almost nothing | #488 |

Defects 1–5 were found at smoke scale before the full run; defect 6 was found only through the missing-deletion failure described in Note S3. The maintainers fixed #466 and #468–#470 in Clair3 v2.0.4 (PR #473) and closed #467. Defects 6 and 7 were open at the time of writing; both are present in v2.0.5.

A related fragility, reported inside draft 2, is a SIGALRM race in the `CreateTrainingTensor.py` wrapper: a child process can die while the wrapper still exits with status 0. Because of it we check the outputs of every tensor step rather than its exit code.

### S2. Corrupted downloads from ENA

Two of seven ONT downloads (95HPH-4 and T3) had exactly the expected file size but the wrong md5.

**Mechanism.** When a transfer from `ftp.sra.ebi.ac.uk` over HTTPS is interrupted, the server writes a short XML error document into the response body, for example <Error><Code>SocketException</Code>…Connection reset…</Error> (105 bytes). A resumed download (`wget -c`) then appends after that insert. The file reaches its expected length while containing an XML fragment in the middle, so a size check passes and only a checksum reveals the damage.

**Detection.** Every FASTQ is compared with the `fastq_md5` field of the ENA filereport before use.

**Repair.** `training/ena_repair.py` locates the inserted fragment, re-fetches only the affected byte ranges and re-checks the md5. For 95HPH-4 the insert was at offset 7,167,501,991 and for T3 at 2,572,993,823; both files were repaired to the expected md5 without a full re-download.

This is a property of the download path, not of the data, but a pipeline that trusts file size silently trains on corrupted reads.

### S3. Label-quality fixes, in order of discovery

Four defects in our own labelling were found in sequence. Each was invisible in the training loss and was caught only by an independent check.

**1. Ambiguous alignment blocks (trusted regions).** `show-snps -C` reports variants only from alignments with an unambiguous mapping, while the many-to-many `dnadiff` blocks used to build the trusted region keep positions that have several alignments. True SNPs at those positions were therefore present in the region but absent from the labels, that is, labelled as reference. Found by comparing assembly truth with Illumina truth, which showed an excess of Illumina-only SNPs in multiply aligned sequence. Fixed by subtracting every reference position covered by more than one raw nucmer alignment: 2.2–2.6 Mb per isolate, 0.7 Mb for T3 (Table S5).

**2. Mitochondrial depth thresholds.** Callable sequence was first defined with one depth window for the whole genome. Mitochondrial depth is 5–60 times nuclear (median 567–4831× against 70–118×), so the mitochondrial genome fell outside the window and dropped out of the Illumina region entirely. Fixed by computing separate medians and windows for nuclear and mitochondrial sequence. A guard in the notebook now stops the run if less than 10 kb of mitochondrial sequence survives cleaning in any training isolate.

**3. Deletion holes (`samtools depth` without `-J`).** By default `samtools depth` does not count deleted bases, so a true deletion leaves a hole of depth 0 and the depth-derived training region acquires a one-base gap at every true deletion. Combined with defect 6 of Note S1, which tests the first deleted base, this discarded every deletion label: the v3 bins contained 0 `DelDel` labels against 5,914 with uncleaned labels, and the resulting model called 1 of 276 true deletions in O-219 while calling insertions normally. The same holes also excluded all 276 Illumina-truth deletions from the evaluation as border variants, so the benchmark did not show the failure; it surfaced when we noticed that only 138 of 474 Illumina indels had been scored at all. Fixed by counting deletions in depth (`samtools depth -J`) and retraining; the v4 bins hold 1,841 deletion and 1,874 insertion labels (Table S5b).

**4. Asymmetric treatment of indels at the mask border.** A left-normalised homopolymer deletion is anchored on the base before the run, so its deleted bases can lie inside a low-complexity mask while the anchor lies outside; vcfdist then drops it as a border variant, whereas an insertion at the same place is scored. Fixed by subtracting the low-complexity mask extended 1 bp to the left from every evaluation region, so that insertions and deletions are excluded together.

The lesson we draw is in the main text: validation loss cannot reveal a missing class, because the v3 validation set lacked deletions in exactly the same way as its training set. Counting labels per genotype class in the final bins costs minutes; the training notebook now stops if any indel class is absent.

### S4. Hardware and timings

**Machine.** A virtual machine with 8 AMD EPYC-Genoa vCPUs (one thread per core), 15 GB of RAM and a 16 GB swap file. No GPU was used for the released model.

**Wall-clock time.** From the run log `logs/chain.log`:

| Stage | Period | Duration |
| --- | --- | --- |
| Downloads, md5 verification and repair, alignment, first tensor build | 7 Nov 22:32 → 9 Nov 00:18 | 25 h 45 min |
| v4: Illumina truth recomputed with `samtools depth -J`, label cleaning | 12 Nov 07:35 → 07:41 | 6 min |
| v4: representation unification, tensor generation, bin merging | 12 Nov 07:41 → 15:08 | 7 h 27 min |
| v4: training of both networks | 12 Nov 15:08 → 19:12 | 4 h 04 min |
| v4: calling, evaluation with vcfdist, packaging | 12 Nov 19:12 → 19:36 | 24 min |

The released model was produced by rerunning everything from label cleaning onwards on the existing alignments, which took 12 h. A complete rerun from public reads on the same machine is therefore about a day and a half, most of it downloads, alignment and tensor generation rather than training.

Three later analyses, on the same machine: accuracy against depth, 5 h 39 min; validation of the PyTorch conversion with Clair3 v2.0.5, 17 min; the R9.4.1 comparison, 42 min.

**Training.** From `logs/run_v4_p5.log`: the full-alignment network ran 116 steps per epoch at 1,065–1,071 s per epoch, the pileup network 376 steps per epoch at 379–406 s. Ten epochs each, so 3.0 h and 1.1 h respectively.

**Memory.** From `logs/mem_peak.tsv` and `logs/mem_tensors.tsv`, sampled during phase 4:

| Step | Peak resident memory |
| --- | --- |
| UnifyRepresentation (single process) | 9,876 MB |
| CreateTensorFullAlignment (single process) | 428 MB |
| CreateTensorPileup (single process) | 127 MB |
| Tensor generation, all parallel processes together | 12,706 MB |

Free memory fell to 609 MB and swap use peaked at 999 MB. Representation unification is the memory bottleneck: on a chromosome of about 8 Mb a single process exceeds 9 GB, so it was run with one job at a time, while tensor generation was parallelised. This is why 16 GB of swap was added: before it existed, the out-of-memory handler had killed this stage.

**GPU.** Training was profiled on a Colab T4 at smoke scale during development and showed no meaningful speed-up, because Train.py is limited by reading tensors from HDF5 rather than by arithmetic. The released model was therefore trained on CPU. That profiling log is not part of the released material; the CPU epoch times above are.

### S5. Regions and label composition

**Table S5a. Regions and labels per isolate.** The trusted region is the one-to-one alignable sequence outside repeats, low-complexity sequence and ambiguously aligned blocks. For the five training isolates it was then intersected with the Illumina-callable region and reduced by a mask of ±10 bp around every assembly–Illumina disagreement (mode “Illumina”); for 95HPH-4, which has no Illumina data, the mask covers ±10 bp around every assembly indel and only SNP labels are kept (mode “indel mask”). The final region is the one used for training or evaluation. Label counts are ALT alleles after left-normalisation inside that region. Sources: `work/truth/<isolate>/`, `work/illumina_truth/<isolate>/`.

| Isolate | Role | Mode | Trusted, Mb | Illumina, Mb | Final region, Mb | Mask, Mb | mtDNA in region, kb | SNP | INS | DEL |
|---|---|---|---:|---:|---:|---:|---:|---:|---:|---:|
| FJ95085 | train | Illumina | 34.33 | 34.10 | 34.09 | 0.017 | 30.1 | 9,452 | 242 | 240 |
| 95HPH-4 | train | indel mask | 33.94 | — | 33.91 | 0.025 | 30.1 | 9,984 | 0 | 0 |
| Guy11 | train | Illumina | 34.78 | 34.54 | 34.54 | 0.003 | 26.9 | 1,192 | 44 | 31 |
| O-135 | train | Illumina | 34.29 | 34.00 | 33.99 | 0.013 | 24.6 | 8,007 | 161 | 117 |
| O-137 | train | Illumina | 34.35 | 34.07 | 34.06 | 0.013 | 26.1 | 9,301 | 127 | 147 |
| O-219 | held-out | — | 34.36 | 34.05 | 34.36 | — | 30.0 | 8,687 | 765 | 497 |
| T3 | external | — | 34.92 | — | 34.92 | — | 30.1 | 228,778 | 14,437 | 10,669 |

For O-219 and T3 no cleaning applies: the labels shown are the assembly truth, used as the secondary benchmark. O-219 is additionally evaluated against independent Illumina truth inside its 34.05 Mb Illumina region, which is the primary benchmark of the paper.

Two notes on reading this table. The confirmed-indel counts match the “both” column of Table 2 in the main text, except for FJ95085, where Table 2 reports 483 against the 482 counted here; Table 2 counts VCF records from `bcftools isec`, whereas this table counts ALT alleles after normalisation. The Illumina region can exceed the final region by a few kb because it is built before the disagreement mask is subtracted.

**Table S5b. Genotype composition of the v4 full-alignment training bins.** Clair3 encodes the genotype as one of 21 classes. Counts are from the label audit that the notebook runs after every change of training labels (`logs/v4_label_guard.txt`); classes with no label are omitted. Total 264,899 tensors.

| Class | Count | Class | Count |
|---|---:|---|---:|
| CC | 76,217 | DelDel | 1,841 |
| TT | 65,907 | InsIns | 1,874 |
| GG | 62,318 | ADel | 18 |
| AA | 56,668 | TDel | 8 |
| AC, AG, CT | 8 each | CIns | 12 |
| AT | 4 | AIns, TIns | 4 each |

The indel classes are what the audit exists for: in the v3 bins, built before the depth fix of Note S3, `DelDel` was 0 while `InsIns` was unaffected. The homozygous classes dominate because the organism is haploid and Clair3 samples non-variant candidates in proportion to true variants.

### S6. Accuracy against assembly truth

These are the secondary benchmarks. Assembly truth for O-219 and T3 comes from a Canu assembly of the same ONT reads that are being called, so a model that reproduces nanopore assembly errors scores higher here; this is why the primary benchmark of the paper is independent Illumina truth. Quality thresholds are chosen at maximal F1 per model and variant type, and confidence intervals are block bootstraps over 100 kb blocks, as in the main text.

Model names: **moryzae** is the released fine-tuned model (v4); **moryzae_v2** was trained on uncleaned labels; **moryzae_v3** is the intermediate model that lost its deletion labels (Note S3); **generic** is `r1041_e82_400bps_sup_v420` and **bacteria** is `r1041_e82_400bps_sup_v430_bacteria_finetuned`. Source: `bundle/expected/results_tables.md` in the released capsule.

**Table S6a. O-219 SNPs against assembly truth within the trusted region.**

| Model | TP / FN / FP | Precision | Recall | F1 [95% CI] |
| --- | --- | ---: | ---: | --- |
| moryzae (v4) | 7,243 / 1,375 / 529 | 0.932 | 0.840 | 0.884 [0.835–0.933] |
| moryzae_v2 | 7,276 / 1,342 / 597 | 0.924 | 0.844 | 0.882 [0.834–0.930] |
| moryzae_v3 | 7,240 / 1,378 / 521 | 0.933 | 0.840 | 0.884 [0.835–0.933] |
| generic | 7,040 / 1,578 / 526 | 0.930 | 0.817 | 0.870 [0.817–0.920] |
| bacteria | 7,214 / 1,404 / 598 | 0.923 | 0.837 | 0.878 [0.828–0.926] |

**Table S6b. O-219 indels against assembly truth within the trusted region.**

| Model | TP / FN / FP | Precision | Recall | F1 [95% CI] |
| --- | --- | ---: | ---: | --- |
| moryzae (v4) | 482 / 590 / 124 | 0.794 | 0.450 | 0.574 [0.516–0.632] |
| moryzae_v2 | 570 / 502 / 148 | 0.792 | 0.532 | 0.636 [0.578–0.691] |
| moryzae_v3 | 307 / 765 / 131 | 0.700 | 0.286 | 0.407 [0.355–0.459] |
| generic | 298 / 774 / 125 | 0.704 | 0.278 | 0.399 [0.349–0.448] |
| bacteria | 384 / 688 / 757 | 0.336 | 0.358 | 0.347 [0.312–0.382] |

This is the reversal quoted in the main text: against this truth the uncleaned-label model leads on indels, 0.636 against 0.574, while against independent Illumina truth on the same isolate the order reverses to 0.724 against 0.813. The v3 row shows the missing-deletion failure from the outside: recall 0.286 against 0.450.

The chemistry-matched R9.4.1 models were scored on the same set in a separate run, with its own bootstrap (`training/analysis/r941check/`): SNP F1 0.878 for `r941_prom_hac_g360+g422` and 0.875 for `r941_prom_sup_g5014`; indel F1 0.643 and 0.506. The hac model leads on indels here for the same reason as the uncleaned-label model.

**Table S6c. Amplicon loci and the mitochondrial genome.** These sets contain few variants, so they are descriptive; they are the source of Section 3.6. Counts are variants, and the loci are cyt *b*, *CYP51*, *Bos1* and *AVR-Pita* intersected with the trusted region.

| Set | Variant | moryzae (v4) | moryzae_v2 | moryzae_v3 | generic | bacteria |
| --- | --- | --- | --- | --- | --- | --- |
| O-219 loci | SNP | 2 of 4 | 2 of 4 | 2 of 4 | 2 of 4 | 2 of 4 |
| O-219 loci | INDEL | 0 of 2, no FP | 0 of 2, no FP | 0 of 2, no FP | 0 of 2, 5 FP | 0 of 2, no FP |
| O-219 mtDNA | SNP | 0 of 2 | 0 of 2 | 0 of 2 | 0 of 2 | 0 of 2 |
| O-219 mtDNA | INDEL | 0 of 12, 2 FP | 0 of 12, 1 FP | 0 of 12, 1 FP | 4 of 12, 18 FP | 0 of 12, 5 FP |

| Set | Variant | moryzae (v4) | moryzae_v2 | moryzae_v3 | generic | bacteria |
| --- | --- | --- | --- | --- | --- | --- |
| T3 loci | SNP | 24 of 24, no FP | 21 of 24 | 21 of 24 | 23 of 24 | 22 of 24 |
| T3 loci | INDEL | 2 of 3 | 1 of 3 | 1 of 3 | 1 of 3 | 1 of 3 |
| T3 mtDNA | SNP | 6 of 17, 2 FP | 7 of 17, no FP | 6 of 17, 2 FP | 6 of 17, no FP | 7 of 17, no FP |
| T3 mtDNA | INDEL | 2 of 38 | 3 of 38 | 2 of 38 | 2 of 38 | 3 of 38 |

In O-219 the Illumina data contain no mitochondrial variant at all, so the 2 SNPs and 12 indels of the assembly truth there are most likely assembly errors; what the table shows for that row is therefore how many spurious calls each model makes, and the generic model makes 22. Mitochondrial truth for T3 comes from an ONT-only assembly and is not independent.

### S7. Screening public nanopore runs for cyt *b* G143A

**Aim.** To find a public isolate carrying a true mitochondrial variant together with nanopore reads, so that mitochondrial calling could be benchmarked on a real positive. The G143A substitution in cytochrome *b* confers resistance to QoI fungicides and is the single most relevant mitochondrial marker for this pathogen.

**Target.** Position 8337 of the Guy11 mitochondrial genome OP095391.1, the second base of codon 143 of *cob* (CDS 7,910–9,091, translation table 4). The wild-type codon is GGT in the protein context …YGQMSLW**G**ATV…; G143A is GGT $\rightarrow$ GCT.

**Method.** All ONT runs under `tax_tree(318829)` were taken from ENA: 153 runs, of which 152 have FASTQ files (`ont_runs.tsv`). For each run the first 60 MB of the FASTQ were mapped to the mitochondrial genome with minimap2 `map-ont` and piled up with `samtools mpileup` at MAPQ $\geq 10$ (`screen_one.sh`, eight runs in parallel through `run_all.sh`). 148 runs reached depth $\geq 3$ at the codon (`results.tsv`). Code and per-run base counts: `training/analysis/g143a_screen/`.

**Result.** One isolate carried the alternative allele: **ZM1-2**, a wheat-blast strain from Zambia (BioProject PRJNA849498), in all five of its MinION runs, with C in 95–100% of reads. The other 147 covered runs, including ZM2-1, B71 and T3, carried the wild-type G.

Deeper sampling of one run (300 MB of SRR19903160) gave C in 89 of 97 reads, from both strands (46 and 43), with mean base quality 21.7 for C against 5.5 for G. The released capsule, run locally without network access, called `OP095391.1 8337 G>C PASS` at allele fraction 0.9294 with both the fine-tuned and the bacterial model.

**The signal is not confirmed by an independent technology.** Illumina reads of the same strain, from a separately submitted DNA sample (SRR19854872, BioSample SAMN29254576), show the wild-type G in 219 of 219 reads, and the deposited assembly GCA_026261775.1 carries GGT.

This is not a single-site basecalling artefact. Of the 12 mitochondrial SNPs called from the nanopore reads at allele fraction $\geq 0.8$, six were absent from the Illumina reads of the same strain: 8337 (G143A), 9341, 10956, 15080, 15110 and 17539. For the control strain ZM2-1 from the same study all 47 mitochondrial SNPs were confirmed. Nuclear concordance by the same procedure was similar for the two strains, 81.7% and 85.2% at about $8\times$ nanopore and $11\times$ Illumina coverage, so the difference is specific to the mitochondrial genome. Per-variant table: `zm1-2_mt_pass_ont.tsv`; comparison script: `concord.py`.

**Interpretation.** The two DNA samples of ZM1-2 carry different mitochondrial haplotypes, as expected from heteroplasmy that resolved differently in two subcultures, or from a mixed culture. Public data cannot distinguish these possibilities.

**Consequences.** A G143A call should be reported with its allele fraction and treated as a property of the DNA sample rather than of the strain. And, for this paper, public data contain no independently confirmed G143A isolate with nanopore reads, which is why mitochondrial calling remains unbenchmarked on true variants.

### S8. Search for published variant-calling models for filamentous fungi

#### Purpose

The Introduction states that no Clair3 or DeepVariant model has been published for a filamentous fungus. This note records the search supporting that statement, so a reader can repeat it.

#### Date and scope

Searched on 11 December 2026. The claim concerns a released, reusable **model** (trained weights) for a filamentous fungus, not pipelines or studies that call variants in fungi with existing models.

#### Model repositories examined

| Source | Models found | Fungal model |
| --- | --- | --- |
| Clair3 model directory | `r941_prom_hac_g238`, `r941_prom_hac_g360+g422`, `r941_prom_hac_g360+g422_1235`, `r941_prom_sup_g506`, `r941_prom_sup_g5014`, `r1041_e82_400bps_sup_v420`, `r1041_e82_400bps_sup_v430_bacteria_finetuned`, `hifi`, `hifi_revio`, `hifi_sequel2`, `ilmn`, `ont`, `ont_guppy2`, `ont_guppy5`, `ont_porec`, and a `chm13_grch38/` directory | None |
| Clair3 repository | Human models for ONT, PacBio HiFi and Illumina, plus the bacterial fine-tune announced in v1.1.1 (19 May 2025) | None |
| ONT Rerio | Clair3 models named by chemistry and basecaller version only (for example `r1041_e82_400bps_sup_v520`), with no organism other than the implied human training data | None |
| DeepVariant | Model types WGS, WES, PACBIO, ONT_R104 and HYBRID_PACBIO_ILLUMINA. The documentation states that the included models are trained only on human data | None |

Addresses checked:

- Clair3 model directory: https://www.bio8.cs.hku.hk/clair3/clair3_models/
- Clair3 repository: https://github.com/HKU-BAL/Clair3
- ONT Rerio: https://github.com/nanoporetech/rerio
- DeepVariant: https://github.com/google/deepvariant

The only non-human model released for either caller is the Clair3 bacterial fine-tune, which is the base model of this work.

#### Literature searched

Queries combined the caller names (Clair3, DeepVariant, Medaka) with fungal terms (filamentous fungus, fungal plant pathogen, *Pyricularia*/*Magnaporthe*, *Aspergillus*, *Candida*, *Fusarium*, *Botrytis*, *Zymoseptoria*, *Sac-*

*charomyces*) and with training terms (fine-tuned, retrained, custom model, training data, haploid).

Nearest related work found, none of which releases a fungal model:

- Benchmarking of deep-learning callers on bacterial nanopore data (reference [9] of the main text), which motivated the bacterial fine-tune and states that these callers are trained on human data.
- Clair3 derivatives trained on human data: Clair3-Trio for family trios and Clair3-RNA.
- DeepVariant guidance for non-human species, which describes a species-specific model for mosquito (*Anopheles gambiae*) and notes that DeepVariant is written as a diploid caller, so a haploid fungal genome is outside its stated scope.
- GVRP, which refines DeepVariant calls for non-human species with a machine-learning filter instead of retraining per species.
- ZymoR (Maździarz M, et al. *World J Microbiol Biotechnol* 2026;42:549. doi:10.1007/s11274-026-05287-0), an amplicon workflow for fungicide-resistance profiling in *Zymoseptoria tritici*. Its public repository documents alignment-based haplotype identification with minimap2 and samtools and names no trained variant-calling model. The full text is behind a subscription and was not read, so this description rests on the abstract and repository documentation only.

Clair3 issue #489 in the search results is our own report, arising from this work, and is not independent evidence.

#### Limitations of this search

A search of public repositories and literature cannot exclude an unpublished or privately distributed model, nor a model released after the search date. The claim is therefore stated as “to our knowledge” and is limited to published models. It does not assert that no one has fine-tuned a caller for a fungus, only that no such model was found as released and documented.

#### How to repeat

Re-check the four repositories in the table for any model whose name or documentation states a fungal organism, and repeat the literature queries above. If a fungal model has appeared, the Introduction sentence and this note must be updated before submission.

### S9. Complete variant-calling benchmark

**Table S9.** Complete variant-calling results. Counts are TP / FN / FP variant events; precision, recall, F1 and paired ΔF1 (fine-tuned v4 minus the row model) are reported with 95% block-bootstrap confidence intervals for F1 and ΔF1. Quality thresholds maximise F1 for each model and variant type. R9.4.1 hac and sup are the chemistry-matched Clair3 models; generic v420 and bacterial v430 are R10.4.1 models.

**True negatives (TN).** N/A means not applicable to this event-based benchmark, not zero or missing data. vcfdist matches variant events and does not define or enumerate a common set of negative events, especially for indels with different lengths and representations. Subtracting TP, FN and FP from the number of reference bases would mix event counts with base counts and would not yield a valid TN count. We therefore report precision, recall and F1 rather than specificity or accuracy based on an undefined TN denominator. A per-base TN analysis would require a separately specified task and a new evaluation.

**Sources:**

- Released capsule: `bundle/expected/results_tables.md`.
- R9.4.1 comparison: `training/analysis/r941check/results_tables.md` (same evaluation, separate bootstrap run).

#### S9.1. O-219 vs Illumina — SNP

| Model | TP / FN / FP | TN | Precision | Recall | F1 [95% CI] | ΔF1 [95% CI] |
| --- | --- | --- | --- | --- | --- | --- |
| **fine-tuned (v4)** | 7173 / 621 / 92 | N/A | 0.987 | 0.920 | **0.953** [0.920–0.977] | — |
| uncleaned labels (v2) | 7191 / 603 / 172 | N/A | 0.977 | 0.923 | 0.949 [0.916–0.973] | +0.004 [0.002–0.006] |
| R9.4.1 hac | 7167 / 627 / 148 | N/A | 0.980 | 0.920 | 0.949 [0.914–0.975] | +0.004 [−0.002–0.013] |
| R9.4.1 sup | 7188 / 606 / 316 | N/A | 0.958 | 0.922 | 0.940 [0.905–0.967] | +0.013 [0.004–0.026] |
| generic v420 (R10.4.1) | 6896 / 898 / 144 | N/A | 0.980 | 0.885 | 0.930 [0.891–0.961] | +0.023 [0.012–0.038] |
| bacterial v430 (R10.4.1) | 7126 / 668 / 92 | N/A | 0.987 | 0.914 | 0.949 [0.915–0.975] | +0.003 [−0.001–0.008] |

#### S9.2. O-219 vs Illumina — INDEL

| Model | TP / FN / FP | TN | Precision | Recall | F1 [95% CI] | ΔF1 [95% CI] |
| --- | --- | --- | --- | --- | --- | --- |
| **fine-tuned (v4)** | 183 / 71 / 13 | N/A | 0.933 | 0.720 | **0.813** [0.773–0.854] | — |
| uncleaned labels (v2) | 184 / 70 / 70 | N/A | 0.723 | 0.724 | 0.724 [0.679–0.767] | +0.089 [0.056–0.123] |
| R9.4.1 hac | 183 / 71 / 49 | N/A | 0.791 | 0.720 | 0.754 [0.709–0.793] | +0.059 [0.022–0.098] |
| R9.4.1 sup | 149 / 105 / 62 | N/A | 0.709 | 0.587 | 0.642 [0.595–0.689] | +0.171 [0.127–0.220] |
| generic v420 (R10.4.1) | 128 / 126 / 41 | N/A | 0.757 | 0.504 | 0.605 [0.549–0.662] | +0.208 [0.155–0.258] |
| bacterial v430 (R10.4.1) | 154 / 100 / 726 | N/A | 0.175 | 0.606 | 0.272 [0.237–0.309] | +0.542 [0.498–0.584] |

#### S9.3. O-219 vs Illumina, incl. low complexity — INDEL

| Model | TP / FN / FP | TN | Precision | Recall | F1 [95% CI] | ΔF1 [95% CI] |
| --- | --- | --- | --- | --- | --- | --- |
| **fine-tuned (v4)** | 189 / 336 / 31 | N/A | 0.858 | 0.360 | **0.507** [0.460–0.552] | — |
| uncleaned labels (v2) | 193 / 332 / 147 | N/A | 0.565 | 0.368 | 0.445 [0.402–0.487] | +0.062 [0.040–0.085] |
| R9.4.1 hac | 205 / 320 / 96 | N/A | 0.683 | 0.390 | 0.497 [0.453–0.538] | +0.010 [−0.022–0.041] |
| R9.4.1 sup | 154 / 371 / 73 | N/A | 0.681 | 0.293 | 0.410 [0.364–0.456] | +0.097 [0.064–0.132] |
| generic v420 (R10.4.1) | 128 / 397 / 42 | N/A | 0.753 | 0.244 | 0.368 [0.320–0.415] | +0.139 [0.106–0.175] |
| bacterial v430 (R10.4.1) | 163 / 362 / 856 | N/A | 0.160 | 0.310 | 0.211 [0.181–0.241] | +0.296 [0.261–0.329] |

| Model | TP / FN / FP | TN | Precision | Recall | F1 [95% CI] | ΔF1 [95% CI] |
|---|---|---|---|---|---|---|

#### S9.4. T3 vs assembly truth — SNP

| Model | TP / FN / FP | TN | Precision | Recall | F1 [95% CI] | ΔF1 [95% CI] |
|---|---|---|---|---|---|---|
| **fine-tuned (v4)** | 222440 / 5518 / 6101 | N/A | 0.973 | 0.976 | **0.975** [0.969–0.979] | — |
| uncleaned labels (v2) | 222348 / 5610 / 6155 | N/A | 0.973 | 0.975 | 0.974 [0.969–0.979] | +0.000 [0.000–0.001] |
| R9.4.1 hac | 222903 / 5055 / 7710 | N/A | 0.967 | 0.978 | 0.972 [0.964–0.978] | +0.002 [−0.001–0.007] |
| R9.4.1 sup | 222915 / 5043 / 8168 | N/A | 0.965 | 0.978 | 0.971 [0.962–0.978] | +0.003 [−0.001–0.009] |
| generic v420 (R10.4.1) | 222051 / 5907 / 6791 | N/A | 0.970 | 0.974 | 0.972 [0.966–0.978] | +0.002 [0.001–0.005] |
| bacterial v430 (R10.4.1) | 222307 / 5651 / 6630 | N/A | 0.971 | 0.975 | 0.973 [0.966–0.979] | +0.001 [0.000–0.004] |

#### S9.5. T3 vs assembly truth — INDEL

| Model | TP / FN / FP | TN | Precision | Recall | F1 [95% CI] | ΔF1 [95% CI] |
|---|---|---|---|---|---|---|
| **fine-tuned (v4)** | 17614 / 6208 / 1722 | N/A | 0.909 | 0.739 | **0.815** [0.806–0.825] | — |
| uncleaned labels (v2) | 18923 / 4899 / 2569 | N/A | 0.877 | 0.794 | 0.834 [0.825–0.843] | −0.018 [−0.023–−0.014] |
| R9.4.1 hac | 19182 / 4640 / 1922 | N/A | 0.907 | 0.805 | 0.853 [0.843–0.863] | −0.037 [−0.042–−0.032] |
| R9.4.1 sup | 19182 / 4640 / 2034 | N/A | 0.902 | 0.805 | 0.851 [0.841–0.861] | −0.035 [−0.040–−0.030] |
| generic v420 (R10.4.1) | 17787 / 6035 / 2494 | N/A | 0.874 | 0.747 | 0.805 [0.796–0.815] | +0.010 [0.005–0.016] |
| bacterial v430 (R10.4.1) | 17993 / 5829 / 2243 | N/A | 0.886 | 0.755 | 0.815 [0.806–0.825] | +0.000 [−0.004–0.005] |

**T3 caveat.** T3 truth is an ONT-only Canu assembly of the same reads that are called. It is a secondary benchmark and can reward reproducing nanopore assembly errors (main text, Section 3.1).
